# INTERSTATE: Experimentally-biased transition pathways for dynamic RNAs

**DOI:** 10.64898/2026.12.10.772916

**Authors:** Harsha Venkatesh, Alisha N Jones

## Abstract

RNA structural diversity is a driving factor for both cellular regulation and disease. These dynamic properties are seen across different types of RNA families, where changing the conformation of the same transcript can achieve different functions within the cell. RNA structural ensembles are thus a mechanism of regulatory control. An experimentally-biased approach that models the making and breaking of these base-pairs is lacking. Here, we establish INTERSTATE, a computational approach designed to incorporate chemical probing data (collected at varying temperatures to amplify weakly populated states, and with varying probes to capture motions from the ms to minutes timescale) as restraints to drive 2D transition pathways. By using the ViennaRNA package to construct free energy landscapes, we study the ensemble transition pathways for the HIV-I Rev Response element (RRE), an RNA that samples two structured states to control viral replication. This approach not only sheds light on the intermediate structures and potential druggable targets of the RRE, but also presents a new pipeline that can now connect deconvoluted ensemble distributions derived from chemical probing experiments.

## Introduction

The past decade of research has reflected a growing awareness and appreciation for RNA structural dynamics (Vicens and Kieft 2022). As RNAs are transcribed, alternatively spliced, and as they exist as mature transcripts in the cell, they sample alternative structures that are critical for their function (Vicens and Kieft 2022; Jones et al. 2022) <u>(Fallon and Jones, 2026)</u>. For example, riboswitches have been shown to exert regulatory control over bacterial messenger RNAs (mRNAs) upon binding to diverse classes of effector molecules (fluoride, amino acids, RNA precursors, and derivatives) (Salvail and Breaker 2023) (Barrick and Breaker 2007). Alternative folded states and conformational dynamics are often required when RNAs interact with RNA-binding proteins to achieve key roles in cellular regulation <u>(Fallon et al., 2026)</u> (Klingler et al. 2025). The noncoding RNA activated by DNA damage (NORAD) was previously reported to have distinct repeat units that alternatively fold to either sequester Pumilio proteins or to reorganize under external stressors into granules <u>(Ziv et al., 2021)</u> (Chorostecki et al. 2021; Lee et al. 2016). These diverse RNA structural dynamics are reflected across nearly all classes of RNAs, ranging from plants to humans, and are also identified in pathogenic organisms such as viruses <u>(Crawford</u> <u>et al., 2026)</u> (Harada 2024).

Experimentally parsing RNA structural ensembles has evolved from running native gels (simply to detect various folds), to non-trivial approaches in nuclear magnetic resonance (NMR) spectroscopy, to deconvolution algorithms being applied to sequencing reads from 2D structure chemical probing experiments (Barnwal et al. 2017) (Bose et al. 2024) (Woodson and Koculi 2009). Cryo-electron microscopy has also been utilized to investigate the conformational dynamics of RNA (Zhang et al. 2021). Though we are able to determine *which* states exist in an RNA structural ensemble (Morandi et al. 2021) (Tomezsko et al. 2020), both in 2D and 3D space, curating experimentally-supported energy landscapes (Bonilla et al. 2024) that describe *how* the RNAs transition between structured states is limited to **a)** snapshots of structured states from NMR or CryoEM linked through molecular dynamics (MD) based approaches (Šponer et al. 2018), or **b)** 2D-refolding approaches that either track total RNA refolding (Chen and Dill 2000), perform Fast Fourier-Transform (Senter et al. 2012) calculations to project the Boltzmann ensemble, or use thermodynamic parameters for fast enumeration of the partition function (Senter et al. 2015).

In this manuscript, we present INTERSTATE, a technique for generating experimentally-biased 2D RNA energy landscapes. We use the human immunodeficiency virus (HIV) 1 rev response element (RRE) (Fernandes et al. 2012), which samples two major structured states, as a model system (Sherpa et al. 2015). Chemical probing experiments can be used to capture alternative structures sampled by an RNA (Kubota et al. 2015). Minor folds, which may correspond to transitory states between two major conformations, are often so sparsely populated that they cannot be detected. We use temperature-dependent dimethyl sulfate mutational profiling (DMS-MaPSeq) to amplify these structures (5°C to 40°C) (Zubradt et al. 2017). Following sequencing, reads are deconvolved using DaVinci to obtain the full ensemble at single-molecule resolution <u>(Yang et al. 2022)</u>. We then utilize *ViennaRNA* to calculate the partition function and project the free energy landscape (FEL) as a function of base-pair distances from the two reference folds of the RRE (Lorenz et al. 2011). When supplementing these landscapes with pseudo-energy restraints (Deigan et al. 2009), we then bias backmapped structural transitions, creating a first-of-its-kind transition pathway that not only connects the two distinct RRE stem loop (SL) states but also identifies hidden transition intermediates that are sampled and supported by experiments.

INTERSTATE expands our ability to identify structural transitions of dynamic RNA without requiring time-intensive (Marušič et al. 2019) and nontrivial biophysical (Bonilla and Jang 2024) approaches or often expensive physics-based simulations (McDowell et al. 2007). This tool also sheds light on potential structured states that could be targeted therapeutically when an RNA is involved in disease (Watmuff et al. 2025).

## Results

### Structural analyses identify an intricately shifting ensemble for the RRE

To obtain experimental restraints for the energy landscape, we carried out DMS-MaPSeq on in vitro transcribed and purified HIV-1 RRE RNA from 5°C to 40°C, in 5°C increments. We calibrated the reaction time using the Arrhenius relationship between existing probing durations known in the literature (Tijerina et al. 2007) (Bose et al. 2024), with a full set of probing durations shown in **Table 1** (see methods).

**Table 1.** Probing duration (minutes) for temperature-dependent DMS modification. Rates are extrapolated using the Arrhenius equation; see methods.

| Temp. | 5<sup>o</sup>C | 10<sup>o</sup>C | 15<sup>o</sup>C | 20<sup>o</sup>C | 25<sup>o</sup>C | 30<sup>o</sup>C | 35<sup>o</sup>C | 40<sup>o</sup>C |
|---|---|---|---|---|---|---|---|---|
| Time (min.) | 115.5 | 67.5 | 40.18 | 24.35 | 15 | 9.39 | 5.97 | 3.85 |

To ensure single-hit kinetics, we varied the concentration of DMS from 2%, 1%, and 0.5%, also including a control condition of 9:1 water and ethanol. Following sequencing, we processed reads with RNAFramework to determine the effects of probe concentration and temperature on the structure of the RNA (**Figure 1A**) (Incarnato et al. 2018). Based on the difference in reactivity between unpaired and paired nucleotides, we identified concentrations where cooperativity of modification was not reflected; for all temperatures except 40°C (2% DMS), the 1% DMS condition was used for folding and entropy calculations (see methods). The Shannon entropies show excellent agreement in local dynamics of the nucleotide (nt) stretch encompassing SL-III and SL-IV (nts 108 to 163), suggesting that the RRE is adopting multiple conformations at these positions (**Figure 1B)**. We used *ViennaRNA* to fold the RNA at each temperature with DMS-MaP-Seq restraints, and found that the overall conformations of SL-I, SL-II, and SL-IV are largely consistent with previous descriptions of the RRE (**Figure 1C)**. However, probing alone only provides a snapshot view of the ensemble average from chemical probing; deconvolution can provide greater granularity in describing the ensemble.

**Figure 1.**
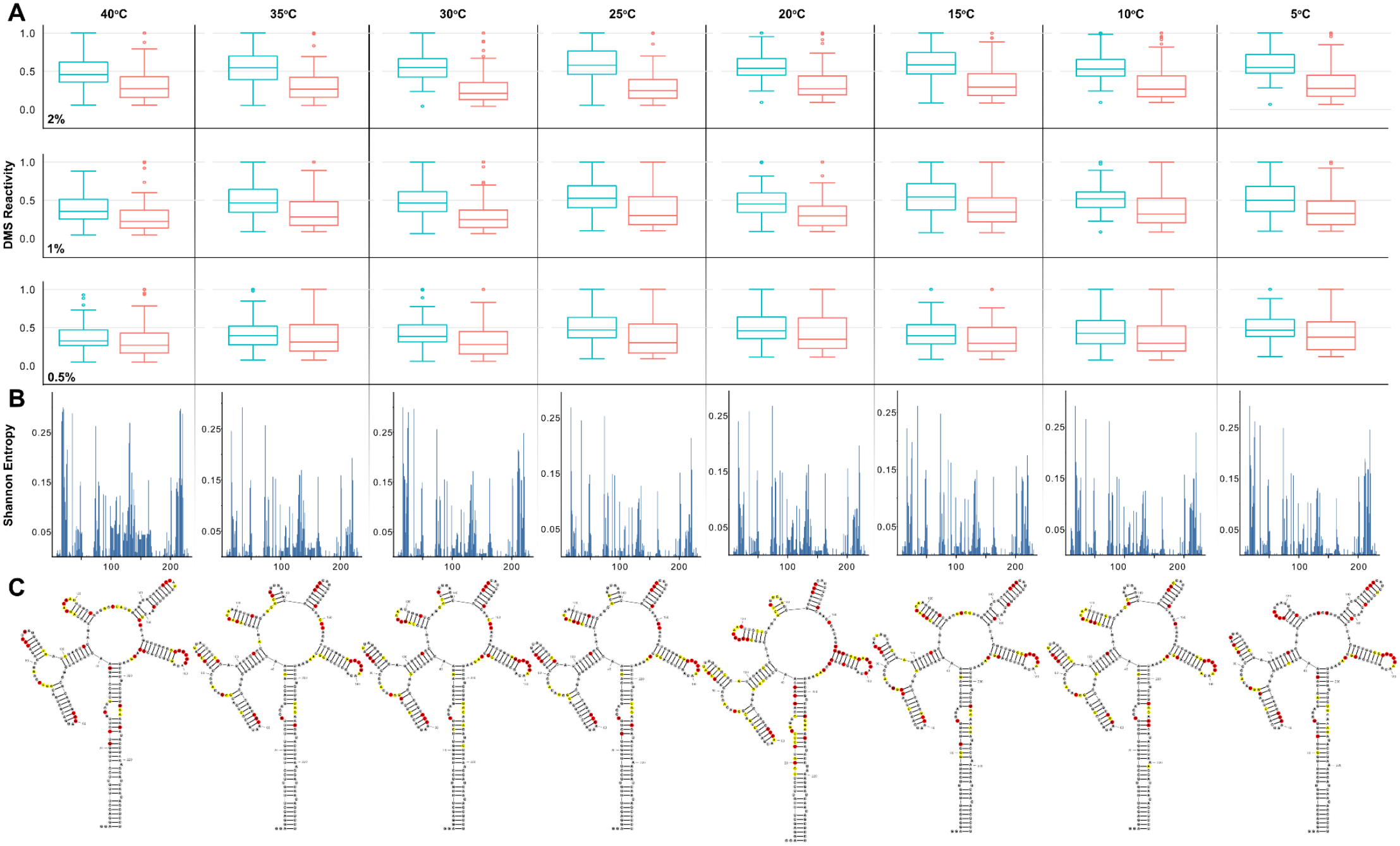
Impact of temperature and DMS concentration on the structure of the HIV-1 RRE RNA. A) Unpaired (cyan) and paired (pink) nucleotide box and whisker plots at various DMS concentrations and probing temperatures. B) Shannon entropy plots. C) Average 2D structure for the HIV-1 RRE. Red, yellow, and black nucleotides correspond to high, medium, and low DMS-reactive nucleotides.

### Alternative DaVinci clustering schemes identify unique structural motifs within the ensemble

We used DaVinci deconvolution to identify the ensemble distributions for the HIV-1 RRE at each screened temperature. In this approach, sequencing reads from chemical probing data are converted into bitvectors, where modified nucleotides on aligned reads are represented with a “1” and native sites are represented with a “0”. Bitvectors are then transformed into folding constraints, which are subsequently incorporated into a stochastic context-free grammar (SCFG) model driven by CONTRAfold (Do et al. 2006). The output dot-bracket library is converted into structural FORGI vectors, and finally processed using dimensionality reduction via principal component analysis (PCA).

Traditionally, K-means clustering is applied to PCA outputs to visualize the distribution of structures across the ensemble. This approach is highly advantageous, particularly when describing ensembles with clear distinctions and a lack of sampling between clusters. However, the same rigid treatment of clusters becomes highly limiting when the ensemble is closely related, making an accurate description of structural transitions quite difficult. To this end, we instead apply Fuzzy C-means (FCM) clustering on our DMS-MaP-Seq data to more accurately visualize the ensemble and expand upon dissection. In the 40°C condition treated with 1% DMS, minor base-pair deviations are still observed when comparing cluster centroids. The cluster populations, however, determined with K-means clustering are reproduced with FCM, making this an appropriate modification to implement when studying structurally dynamic RNA systems (**Figure 2A, B)**. In this condition, both K-means and FCM reveal three broad clusters; notably, structures representing RRE-A and RRE-B are sampled within the same cluster, with additional dynamics observed in all stems. At higher temperatures, lower energy barriers between states enable interchange between the two energetically favorable folds.

**Figure 2.**
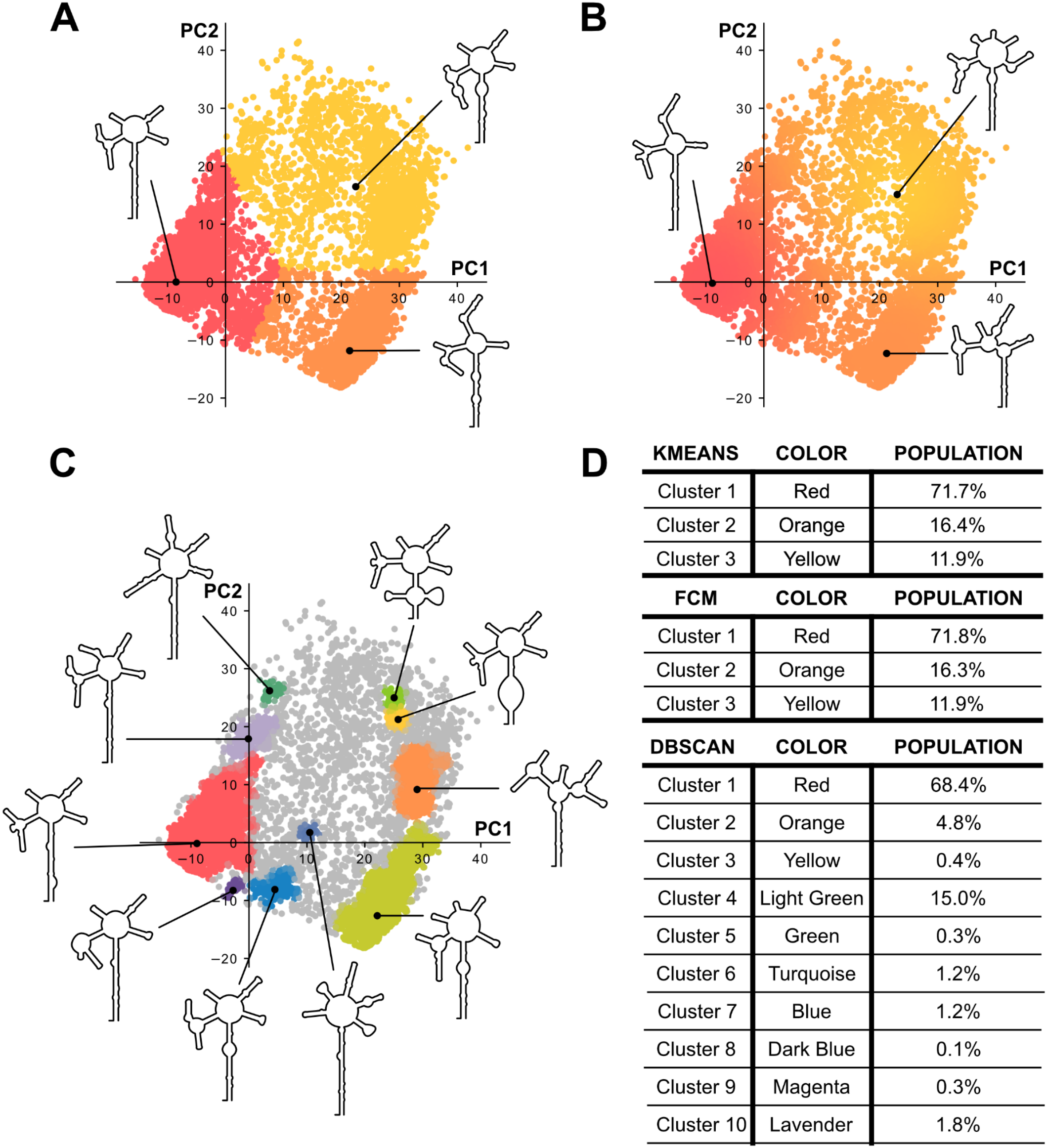
Comparison of clustering approaches in visualizing DaVinci outputs. A) Standard K-means clustering with rigid cutoffs. B) Fuzzy C-means clustering where gradient weights are applied to each structure. C) DBScan clustering, where local regions of dense populations are highlighted. D) Comparison of populations identified with each clustering scheme.

Closer inspection of cluster centroids revealed alternative conformations, where the dynamics of SL-III and SL-IV do not fall into *either* major fold. We interpret these structures as transition intermediates between the major structured states. To validate this, we use density-based scanning (DBScan) (**Figure 2C)**. Here, a strict permitted variation (ε) value of 1 was implemented, where two structures are considered neighbors in the same cluster if the base-pair distance between them is 1 or lower. Roughly 93.5% (27,531) of the entire ensemble (29,445) was clustered into 10 structural groups, with the remaining 6.5% (1,914) of structures ungrouped as noise. This approach identified a wider range of structural motifs from the chemical probing data, with increased dynamics observed in stems I, II, and V (**Figure 2D)**. A minor limitation of applying DBScan is that structures that are involved in dynamic transition processes but are *not* located within the permitted variation are not included during clustering. It is therefore recommended to optimize ε so that sufficient structures are included in each cluster while also avoiding low variability between representative groups.

Given the limitation of DBSCAN in capturing all transition structures within individual clusters, we opted to apply the FCM clustering approach on the full set of temperatures and probing conditions experimentally studied. The structural ensemble of the RRE is sensitive to changes in temperature, indicating differential folding (**Figure 3)**. Analysis of the structures in each plot reveals that the expected RRE folds are more readily sampled at the higher temperatures. DaVinci performed on lower temperature datasets shows a clear shift in the spread of the ensemble. Lowering the temperature almost immediately shifts the ensemble components; this trend is maintained at every temperature investigated. The 5°C condition, treated with 2% DMS, shows a distinct spread of the ensemble when compared to 40°C; the cluster representing folds A (68.9%) and B (10.2%) are split in this lower temperature setting. DaVinci on the RRE can therefore identify shifts in the population as a function of both temperature and probe.

**Figure 3.**
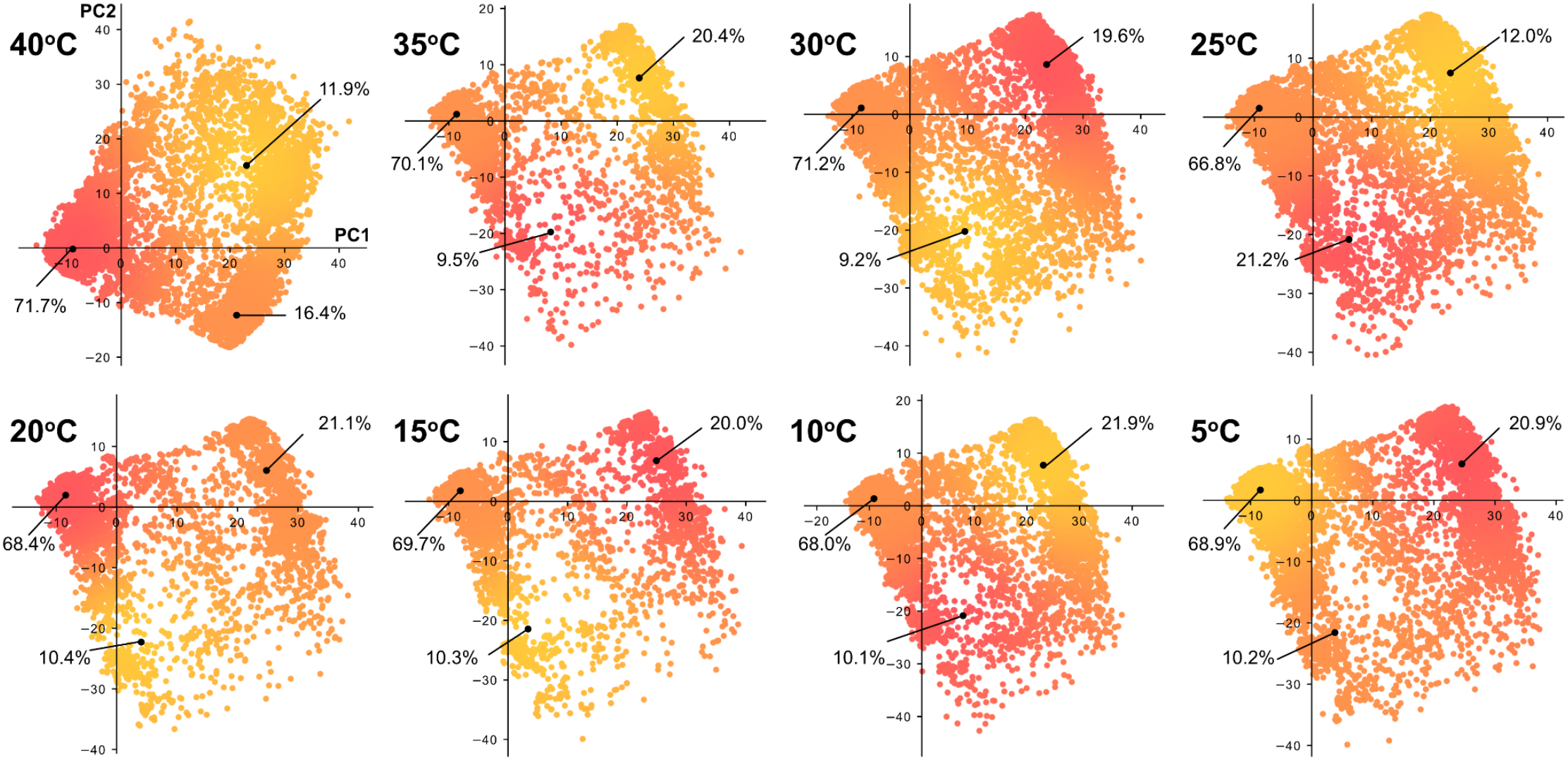
Comparison of DaVinci outputs for different temperatures, ranging from 40°C to 5°C.

### Unbiased landscapes accurately predicted energetics of experimentally derived structures

To connect the structures that comprise the HIV-1 ensemble, we first established a baseline FEL for the full-length RRE using *ViennaRNA*. The partition function calculated using *RNA2Dfold* was used to generate representative structures across the full possible range of RRE structures for the given sequence. We then plotted the FEL of this partition as a function of base pair distances, representing the total number of base-pair deviations away from fold A (κ, x-axis) and fold B (λ, y-axis). In the 40°C landscape, the low energy states bordering the Y and X axes intercepts correspond to the two known HIV-1 RRE folds. These folds characteristically occupy low-energy wells at -96.61 kcal/mol and -90.33 kcal/mol, respectively. At lower temperatures, such as in the 5°C landscape, the energy difference shifts significantly, where RRE-A has a folded free energy of -173.41 kcal/mol, and RRE-B has an energy of -161.52 kcal/mol (**Figure 4A).** The region in the middle represents an uncharted transition space that *must* be sampled during a potential structural transition. The barrier height of saddle point structures for this full transition does not deviate significantly, reaching a maximum of roughly 20 kcal/mol away from the two stable states. The top right of the plot in both temperatures (where K and lambda distances approach 140) shows a higher energy, nearly inaccessible, region of the landscape corresponding to the fully unfolded states.

**Figure 4.**
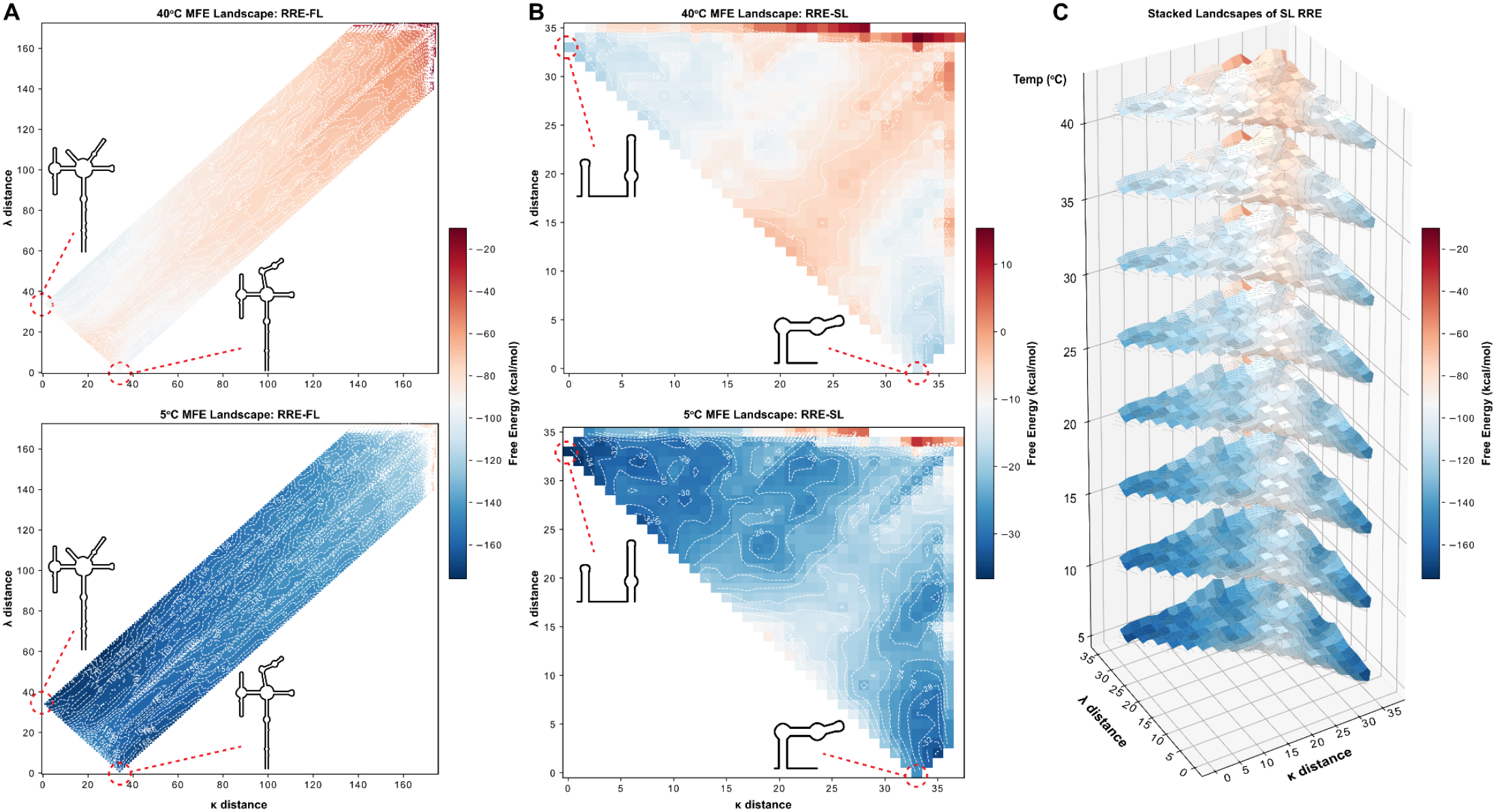
Unbiased FELs of the HIV-I RRE. A) Full-length RRE landscapes at 40°C (top) and 5°C (bottom). B) Short-length RRE landscapes of SL-III and SL-IV at 40°C (top) and 5°C (bottom). C) Stacked landscapes corresponding to each temperature, in 5°C increments from 5°C to 40°C.

Due to computational limitations, full partition function calculations for larger RNAs (often greater than 200 nts) reduce calculation efficiency for future steps. For this reason, we reperformed partition function calculations only on the region of interest encompassing SL-III and SL-IV (nucleotides 108 to 163). The short-length RRE landscape at 40°C shows a higher resolution perspective of the energetic wells and barriers (**Figure 4B**). RRE-A and RRE-B occupy low energy states at -19.64 kcal/mol and -14.74 kcal/,mol, respectively. The barrier height of saddle point structures for this full transition does not deviate significantly, reaching a maximum of roughly 25 kcal/mol away from the two stable states. Again, the lower temperature condition maintains a drop in the minimum free energy; at 5°C the short-length folds of RRE-A (-36.63 kcal/mol) and RRE-B (-26.31 kcal.mol) are separated by a maximum barrier of roughly 44 kcal/mol. This landscape projection approach was repeated at each temperature that we experimentally studied (**Figure 4C**). Visual representation of each stacked landscape shows how raising the temperature of the generated landscape in silico provides a flattening effect; lower temperatures push the equilibrium towards the dominant solution folds, while higher temperatures raise the energy wells so that overcoming intermediary barriers has a higher probabilistic likelihood.

### Barriers trees within unbiased in silico systems oversample kinetic traps across the landscape

The projected landscapes highlight all possible structured space available for the HIV-1 RRE RNA. However, minimum free energy (MFE) folding alone often does not indicate if the structures themselves are plausible. Further, the structures at the extreme points (e.g., κ > 140, λ > 140) on the landscapes represent misfolded or single-stranded RNA, making them energetically inaccessible in physiological conditions. We used *RNAsubopt* to create an energy-sorted list of all secondary structures within 40 kcal/mol of the MFE structure (RRE-A). We determined the optimal free energy window by identifying the minimum energy needed to overcome the energy difference of the lowest temperature condition without reaching computational limitations when enumerating the full partition function. This process was repeated, adjusting the library based on each experimental temperature. The number of structures generated per temperature highlights a range between 3,159,752 (5°C) and 6,532,284 (40°C).

Using suboptimal structure lists as inputs, we calculated the *Barrier* trees and identified saddle points within the unbiased landscape. Similar to phylogenetic relationship trees, the *Barrier* trees represent both energetic minima and saddle points along a structural hierarchy, with well-defined commuter points that enable transition path backtracking. The barrier trees for the 40°C and 5°C unbiased conditions for the short-length RRE show how the energetics of the landscape are altered as a function of temperature (**Figure 5A)**. In the 40°C unbiased condition, RRE-A (-19.64 kcal/mol) is energetically favored against its combined counterpart configuration by 1.04 kcal/mol. At lower temperatures, the energy difference between RRE-A (-36.63 kcal/mol) and RRE-B (-26.31 kcal/mol) becomes increasingly apparent, reaching 5.04 kcal/mol (**Figure 5B)**. The tree reveals the energy barriers that must be overcome to transition between the two structures. The remaining minima on the trees, represented by the vertical end points, are identified with a unique cluster number that can be overlaid onto the FEL.

**Figure 5.**
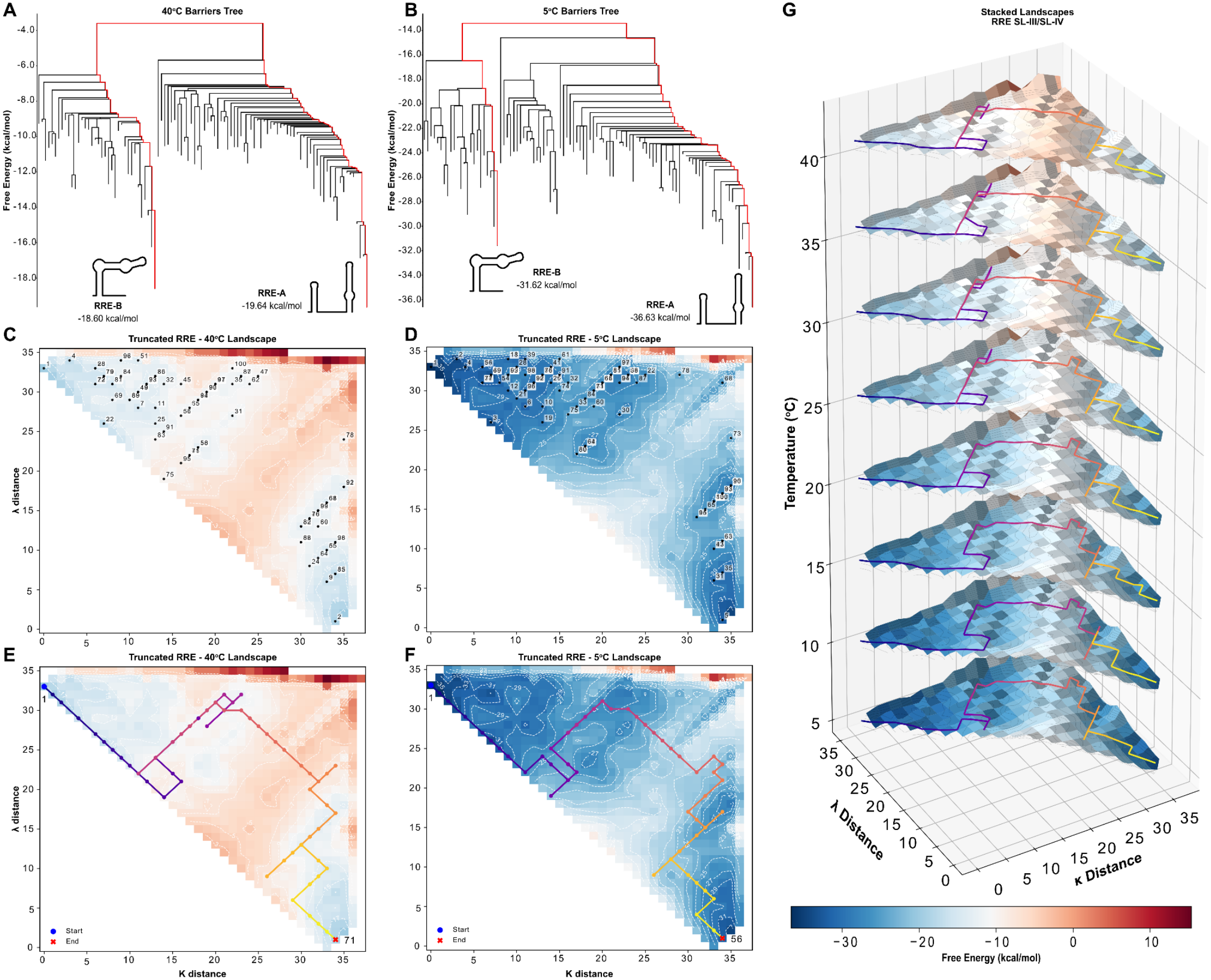
*Barriers* trees of the HIV-I RRE at A) 40°C and B) 5°C. *Barriers* minima clustered overlaid onto the C) 40°C and D) 5°C landscapes, with transition paths corresponding to the same temperatures below (E, F). G) Full stack of all landscapes and transition paths at each temperature studied, ranging from 5°C to 40°C.

We then overlay the minima onto the previously generated free energy landscapes, and can now identify the distribution of sampling of unbiased structure lists. In both the low and high temperature cases, the *Barriers* clusters fall into the lower energy clusters shown by light blue. In both cases, there is also *no* apparent cluster that occupies the middle of the landscape, which is the predicted transition region (**Figure 5C, D)**. This transition boundary is highly relevant, particularly when identifying transient intermediates involved in disease, but is unfortunately not accurately described when using unbiased prediction approaches.

Using the *PathFinder* functionality built into the *Barriers* program of *Vienna*, we connected the unique clusters to reveal the transition path between the two stable states. In the 40°C and 5°C landscapes, we observe that the predicted transition pathway for this interchange *oversamples* the kinetic wells along the landscape. This phenomenon can be seen repeatedly across both high and low temperature landscapes; when κ=10 and λ=25 in the 40°C condition, the pathway forms a loop, sampling the same structures before escaping the energy well and continuing to other states along the pathway (**Figure 5E, F)**. A similar disconnected loop is seen in the 5°C landscape at the same region. For both conditions, the unbiased transition “walks” across the lowest energy states possible, but with the lack of structural information at this high-energy region, the transition path takes a direct jump (κ=20 to 30 and λ=30 to 20), which may not necessarily be physiologically nor energetically accurate.

Using the same approach described above, we also overlay the *Barriers*-derived unbiased transition paths on all temperatures (**Figure 5G**). Comparing the pathway, we see that recursive sampling diminishes as the temperature decreases. Interestingly, in call cases, there is a conserved structure at κ=25 and λ=15 that is repeatedly sampled prior to reaching RRE-B. However, due to the previously described limitations of transition paths generated without restraints, it is unclear whether this is a computational artifact or a true prerequisite structure needed for RRE-B to form.

### DaVinci-derived experimental structures act as guidepoints during transition-path sampling

We used DaVinci to deconvolve DMS reactivity data for the HIV-I RRE, showing a clear gradient of structures along ensembles at different temperatures. Here, we expand upon the possible uses of deconvolution in supplementing, and to a similar extent, validating, existing tools for *in silico* structure prediction. We treat each sequencing read from DaVinci as a possible RNA structure in solution. The 40°C and 5°C conditions, for example, show a clear difference in the distribution of structures across the ensemble, indicating unique sampling from each sequencing experiment (**Figure 6A, B)**. We extracted each self-contained structure corresponding to SL-III and SL-IV (nts. 108 to 163) and overlaid them onto the corresponding landscapes. Unlike the *Barriers* approach alone, the implementation of DaVinci structures fills in missing gaps in transition regions that were previously not sampled, a trend shared at both temperatures (**Figure 6C, D)**. Each point on the landscape indicates a DMS-folded structure, color-coded by cluster membership.

**Figure 6.**
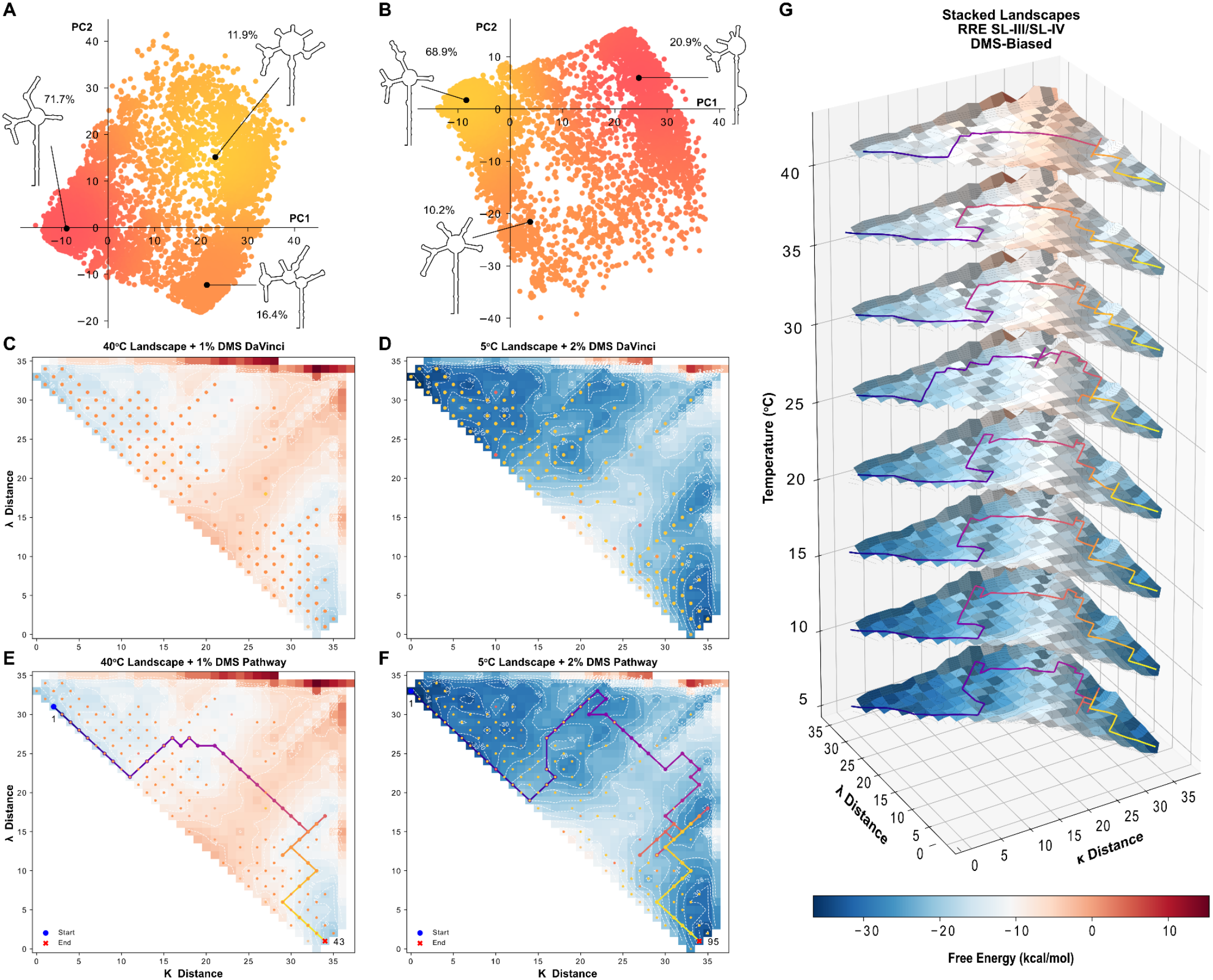
Experimentally-biased transition landscapes of the HIV-RRE. DaVinci outputs of both A) 40°C and B) 5°C DMS probing. Self-contained reads are then overlaid onto the landscapes (C, D). Transition paths identify experimentally derived intermediates (E, D). G) Full stack of DMS-biased transition paths for the HIV-I RRE SL-III/IV.

The average reactivity profiles from probing were fed into *RNASubopt* as pseudo-energy restraints, and the entire *Barriers* pipeline was repeated. The overlaid transition paths with restraints show efficient transition path sampling that has not yet been previously reported. In both the high and low temperatures, recursive transition paths are no longer seen at κ=10 and λ=25; instead, the transition seamlessly avoids the kinetic wells, allowing efficient access to the transition region (**Figure 6E, F)**. Some oversampling is observed at 5°C; in this specific case, we see greater exploration of structural space close to RRE-B, around κ=30 to 35, which was previously not observed (**Figure 6G)**.

Despite these improvements, there is still a missing piece of information describing the transition region in detail. Mainly, the high energy stretch from κ=20 to 30 and λ=25 to 15 remains undersampled, both *in silico* and experimentally. It may be possible that the kinetics of DMS modification work at a slower timescale than that required to probe these shorter-lived transient states. To this end, we also perform selective 2’-hydroxyl acylation and primer extension with mutational profiling (SHAPE-MaP) using the Benzoyl cyanide (BzCN) chemical probe, which boasts a half-life of 0.25 sec (Mortimer and Weeks 2007). We repeated the entire DaVinci to *Vienna* pipeline on an RRE condition treated with 100 mM BzCN at 40°C. The FCM output remained fairly consistent with DMS treatment at the same temperature (**Figure 7A)**, and the *Barrier* tree with a 40 kcal/mol energy window sufficiently sampled the energy barrier between folds A and B (**Figure 7B)**. The DaVinci overlay onto the energy landscape showed increased sampling of the high-energy intermediate structures at 40°C, and supplementation of the suboptimal structure list with BzCN-SHAPE restraints drastically improved the local exploration along the high-energy region in the middle of the landscape (**Figure 7C, D)**. Supplementing diverse probing data into the INTERSTATE pipeline improves the defined transition pathway of dynamic RNA systems.

**Figure 7.**
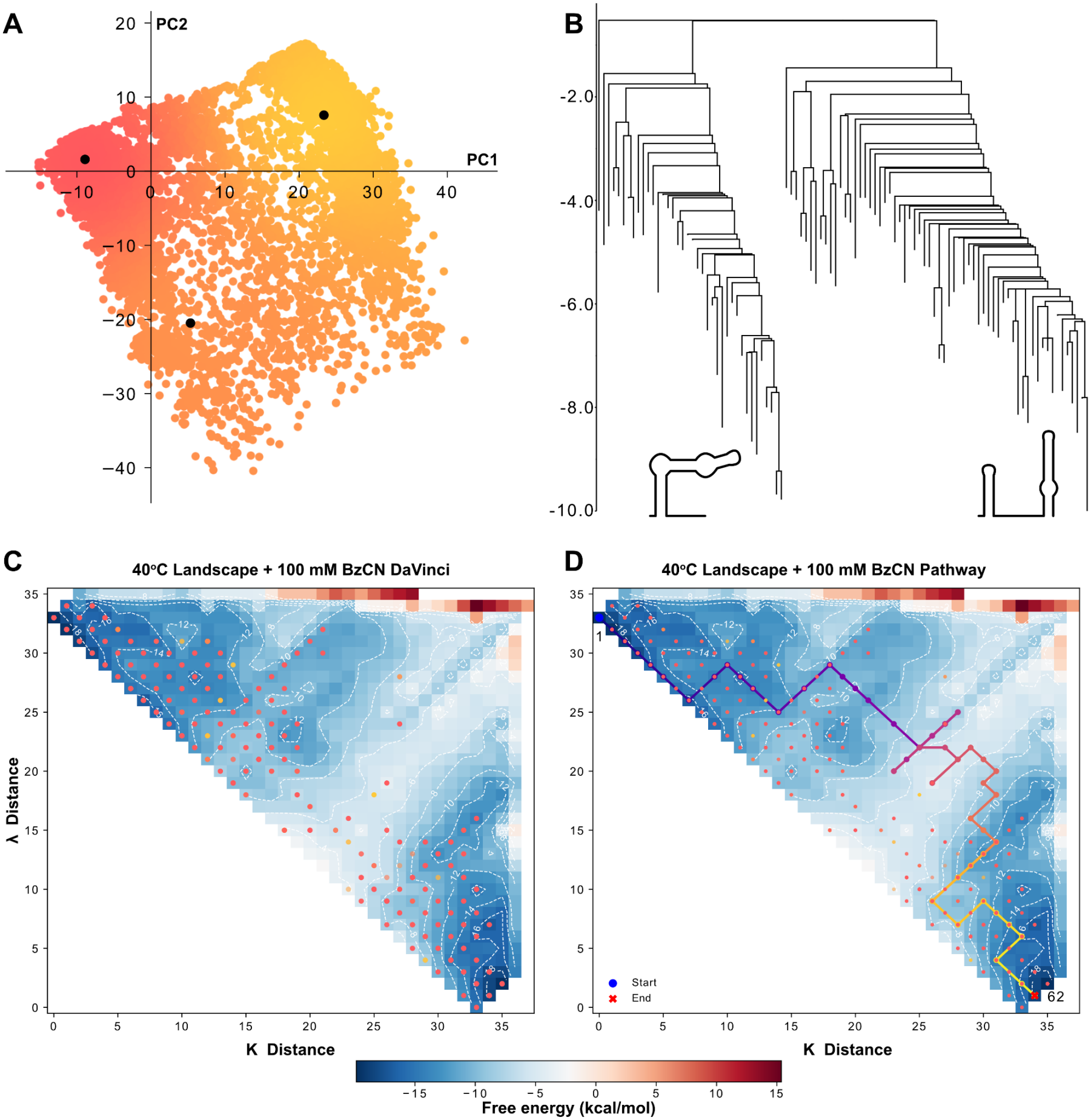
INTERSTATE pipeline for BzCN chemical probing. A) DaVinci output for 100 mM BzCN at 40°C. B) *Barriers* tree showing connectivity between folds A and B. C) DaVinci landscape overlays. D) Transition path biased with BzCN restraints.

## Discussion

Traditionally, energy landscapes for macromolecules such as proteins or RNA have often been mapped as functions of steric variables relating to physical interactions, such as bond distances or distance deviations from a reference structure (Frauenfelder and Leeson 1998). Dill and colleagues introduced the concept of energy landscapes for proteins in 1987, demonstrating how the native protein structure occupies the lowest free-energy state (Dill et al. 1989). While this early framing took a theoretical lens, modern landscapes are frequently constructed from molecular dynamics (MD) simulations using collective variables (CVs) such as root mean square deviation (RMSD) or radius of gyration (RG) (Dill et al. 1989; Hashemian et al. 2016). A key limitation of this approach is the scarcity of experimental data directly describing 3D structures. Because RNA folding is hierarchical, however, 3D structural information can be inferred from 2D secondary structure data (Spitale and Incarnato 2023). Moreover, advances in RNA chemical probing techniques make determining 2D RNA structures in solution increasingly feasible (Wang et al. 2021).

Prior methods have been developed to model 2D structural ensembles, yet each has notable limitations. The FFTBor package computes Boltzmann distributions and transitions across RNA secondary structures using a Fast Fourier Transform <u>(Senter et al. 2012)</u>. RNA2DFold, part of the *ViennaRNA* suite, also generates structural landscapes, but relies on an experimentally driven folding model, driven by Turner’s energy rules, to map relationships within the Boltzmann ensemble <u>(Hofacker and Lorenz 2014)</u> <u>(Lorenz and Clote 2011)</u>. Crucially, both methods are constrained by ensemble size: sampling the full conformational landscape of larger RNAs, such as the HIV-1 Rev Response Element (RRE), incurs an exponentially scaling computational cost. The advantage of *Vienna* tools, however, is that chemical probing restraints can be used when biasing the generated structures, following the approach of Deigan and others (Deigan et al. 2009).

To address these gaps, the central theme of INTERSTATE is integrating experimental and computational approaches to map the pathways by which RNA transitions between stable conformations. Specifically, we model RNA energy landscapes in 2D space and refine them using temperature-dependent dimethyl sulfate (DMS) and selective 2’-hydroxyl acylation analyzed by primer extension and mutational profiling (SHAPE-MaP) experiments (Spitale and Incarnato 2023). As a model system, we demonstrate how the HIV-1 RRE transitions between its two major states in solution <u>(Rausch and Le Grice 2015)</u>.

Our results first identify conserved folds of the RRE SL-III and SL-IV that were previously identified in the literature. Deconvolution with DaVinci elucidated further different possible structured states for the RRE in solution. Of these projected ensembles, our implementation of FCM clustering maintained the distribution of three clusters in solution but assigned gradient weights to each structure. The ensemble notably shifts as the temperature is altered, indicating that the conformational space explored in solution differs as the energy barriers are altered. We then show the full FEL for the HIV-I RRE, identifying rugged low-energetic valleys along with higher energy transition boundaries that are sampled as the full-length RRE transitions between states A and B. Zooming into the region encompassing SL-III and SL-IV, we see that the energy wells of the previously discovered distinct and combined folds of RRE-A and RRE-B are emphasized at lower temperatures, increasing the energy window needed to achieve a transition.

We found that the kinetics of DMS modification do not necessarily capture the transient and short-lived states that are key intermediates during the viral RNA structural shift. Using BzCN, we observed improvements in exploring the local conformational space of this transition, which involve base-pair fraying behaviors that occur at the millisecond scale <u>(Al-Hashimi and Walter 2008)</u>.

Overall, we propose that the INTERSTATE pipeline expands the functionality of chemical probing. We can now move beyond the generation of deconvolved reactivities; by complementing deconvolution with existing *in silico* structure prediction, we are able to capture nucleotide-resolution structural rearrangements for dynamic RNA transitions. This approach can also be directly applied as a complementary tool when using biophysics or physics-based experiments to study RNA structure-function relationships; the intermediate 2D structures that are experimentally validated along the transition pathway can be constructed into 3D counterparts, feeding enhanced sampling approaches such as nudged elastic band simulations.

Elucidating RNA structural transition pathways is essential for understanding how intrinsic folding regulates cellular function <u>(Gracia et al. 2016)</u>. Defined transition pathways also clarify how single-nucleotide polymorphisms (SNPs) and chemical RNA modifications alter conformational dynamics <u>(Lekka and Hall 2018)</u>. Finally, resolving structural landscapes expands the pool of candidate therapeutic strategies when structured RNA motifs drive disease <u>(Wang et al. 2020)</u>.

## Methods

### In Vitro Transcription and RNA purification

The DNA template encoding for the HIV-I RRE was designed and inserted into a vector (Puc-19) via double digestion. After transformation into plasmid using *Escherichia coli* (strain *NEB-5a*), the template was further expressed. After extraction using a Monarch Spin Plasmid Miniprep Kit (New England Biolabs, T1110S ), the sequence was confirmed through third-party Sanger Sequencing (Genewiz). The template encoding for the RRE was amplified by polymerase chain reaction (PCR) using a forward primer containing the T7 promoter sequence. The transcription reaction consisted of roughly 0.64 µM DNA template, 8 mM of each rNTP, 10% polyethylene glycol 8000, and 1× transcription buffer (5 mM Tris, pH 8, 5 mM spermidine, 10 mM dithiothreitol (DTT)), and in-house expressed and purified T7 bacterial RNA polymerase. An initial screen was performed to identify optimal MgCl_2_ conditions necessary for transcription. RNA was *in vitro* transcribed at 37°C (20 mM MgCl_2_) for 3 hours. Purification was performed using high-performance liquid chromatography (HPLC) on a DNAPac^TM^ PA200 column (Thermo Scientific) using 12.5 mM Tris HCl and 6 M urea and eluted with a gradient of 0-500 mM sodium perchlorate. RNA was desalted using Sep-Pak® Plus Long C18 columns (Waters) then lyophilized and resuspended in water.

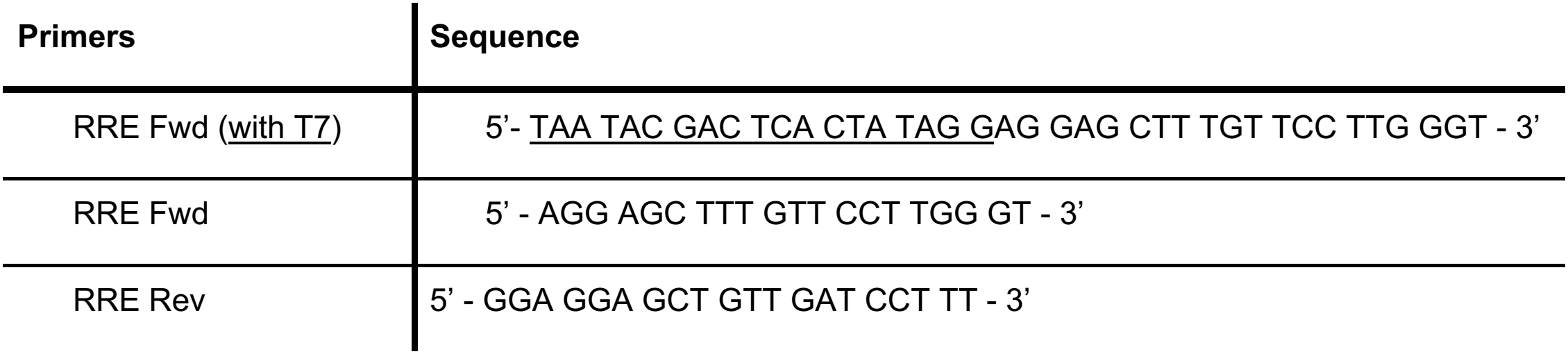

### Temperature-Dependent Chemical Probing

Chemical probing was performed as described in previous literature. Briefly, *in vitro* transcribed RNA was snap-cooled (95°C for 5 min, then immediately cooled on ice) and refolded in a buffer containing 100 mM HEPES (pH 8), 10 mM MgCl_2_, and 100 mM NaCl for 20 minutes. Refolding was performed at the same temperature of probing. For all chemical probing experiments, and at all temperatures, multiple probe concentrations were screened to ensure single-hit kinetics, accumulating to 128 different reaction conditions four probes, four conditions, eight temperatures). For DMS-MaP experiments, RNA was incubated at each temperature with 0.2%, 0.1%, and 0.05% dimethyl sulfate and quenched with 333 mM DTT. For SHAPE-MaP experiments, RNA was incubated with 10 mM, 6 mM, or 3 mM of Benzoyl cyanide (BzCN, TCI Chemicals). SHAPE reactions were also quenched with 333 mM DTT. A control condition (0% DMS, 0 mM SHAPE) was also performed for all conditions at all temperatures. The duration of the probing reaction at each temperature can be found in **Table 2**.

**Table 2.** Probing duration (minutes) calculated via Arrhenius assumptions for each probe at each temperature.

|  | 5<sup>o</sup>C | 10<sup>o</sup>C | 15<sup>o</sup>C | 20<sup>o</sup>C | 25<sup>o</sup>C | 30<sup>o</sup>C | 35<sup>o</sup>C | 40<sup>o</sup>C |
|---|---|---|---|---|---|---|---|---|
| DMS | 115.5 | 67.5 | 40.18 | 24.35 | 15 | 9.39 | 5.97 | 3.85 |
| BzCN |  |  |  |  |  |  |  | 0.5 |

Probed RNA was cleaned up with RNACleanXP beads (Beckman, A63987). SHAPE samples were reverse transcribed using SuperScript II™ (Invitrogen™, 18064022) and DMS samples were reverse transcribed using Induro Reverse Transcriptase (New England Biolabs (NEB), M0681L). The cDNA was purified using AMPureXP beads (Beckman, A63881) and amplified with Phusion High Fidelity Polymerase (Thermo Scientific, F530L). PCR products were again cleaned using AMPureXP beads. Sequencing was performed using Oxford Nanopore Technologies Flongle Flow Cells (ONT, FLO-FLG114). Sequencing results were analyzed using ShapeMapper2, RNAFramework (Incarnato et al. 2018), and visualized with VARNA and RNACanvas.

### Deconvolution of HIV-I RRE Isoforms by DaVinci

The DaVinci pipeline is explained in detail by Yang et al. Raw reads from ONT sequencing were aligned with a reference FASTA sequence and converted into a bitvector, where each mutated base is represented with a 1 and each wild-type base is represented with a 0. The RNA secondary structure library was reconstructed using stochastic context-free grammar (SCFG) folding driven by CONTRAfold, deriving RNA structures that best-represent each mutation profile for each read. Finally, the folded RNA structures were transformed into Forgi vectors describing each structured element as a numeric matrix, and principal component analysis was performed to project the full ensemble. The dimensionality reduction results were clustered using Fuzzy C-means (FCM) and Density-based scanning (DBScan), a modification of the existing DaVinci K-means script. Here, weighted clustering gradients were supplied to each structure instead of rigid cluster cutoffs. In the FCM scheme, the value of *c (*k) was determined from the optimal drop-off point of the elbow and silhouette plots. Representative structures were identified as the maximum expected accuracy states, repeatedly found at cluster centroids. For DBSCan, a permitted variance (ε) of 1 was specified.

### High-performance implementation of DaVinci

Mutational profiles were processed at two levels of parallelism on the NYU Torch High Performance Computing cluster. The DaVinci folding framework was implemented in full using a *Singularity* container (cuda12.1.1-cudnn8.9.0-devel-ubuntu22.04.2) with a read-only overlay holding the Conda environment. At the sample level, individual FASTQ files from sequencing were processed independently in a SLURM array, where each task was allocated 8 CPU cores and 16 GB of memory. At the profile level, structure prediction was parallelized within each sequencing condition. Reads were converted to bitvectors as described above, which were collapsed into unique FORGI identifiers ranked by mutation count. Vectors producing identical constraint sets were removed, so that each distinct constraint from probing was folded only once. Each vector for a given FASTQ file was treated independently and distributed across *N* worker processes using the Python multiprocessing library (Pool.imap). Each worker ran CONTRAfold as described above, and intermediate files were uniquely identified to prevent conflict. Results were returned to the main processes and written to merged output files in the original ranked order, creating an identical output to a local, single sample run.

### In Silico Landscape and Ensemble Generation

The *ViennaRNA* package was installed onto the command line and implemented on a local workstation. The *RNA2DFold* package was first run using the full RRE sequence (nts. 1-236), but later performed only on the sequence of interest encompassing SL-III and SL-IV (nts. 108-163). FELs were projected using by calculating the base-pair distances of each MFE representative from the two reference stem configurations, where k is the number of base pairs deviating from RRE-A (conformation 1, distinct stems) and y is the number of base pairs deviating from RRE-B (conformation 2, combined stems). Landscapes were plotted as a function of their free energies (kcal/mol), and this process was repeated at each temperature experimentally studied. Various Python packages (Numpy, Matplotlib, Pandas, Scipy) were used for visualization; 3D landscapes were stacked by temperature, with a shared energy bar to show differences caused by temperature.

To calculate suboptimal secondary structures of RNA, the *RNASubopt* package was used with a defined energy range of 40 kcal/mol above the MFE. Specific attention was paid to this step, as the structure list can grow exponentially with sequence length and the energy window (for larger systems > 200 nt, stochastic sampling from the Boltzmann ensemble is highly recommended for efficiency, but this assumption may overlook sparsely sampled structures). Suboptimal structures were then sorted by both energy and lexicographic order. In parallel, SHAPE or DMS-biased 2D structure lists were biased according to Deigan et al. 2009, where pseudo energy terms were applied linearly to every nucleotide involved in a stacked pair. For computational limitations described above, the reactivity data for nucleotides 108-163 were applied, generating structure lists for the corresponding sequence. For both unbiased and biased energy lists, the *Barriers* package was used to compute local minima and energy barriers along the landscape. After manual visualization of the *Barriers Tree*, an optimal transition path was backtracked between local minima using PathFinder, corresponding to the combined SL-III/IV and distinct SL-III and SL-IV conformations.

### Biased Transition Landscapes

Using the unbiased *Barriers Trees*, each structure from the optimal transition path was extracted and base-pair distances were calculated from RRE-A and RRE-B. These points were overlaid onto the corresponding landscape at the respective temperature, showing the “unbiased transition.” An equivalent approach was performed for the biased *Barriers Trees*, where each “biased transition” was again overlaid for each probe at each temperature. To identify the degree to which these biased pathways sampled experimentally derived structures, the base-pair distances of *each* DaVinci read from the corresponding probing experiment was also calculated and overlaid onto the landscape. A simple counting scheme was used to show the increase in sampling fidelity once the experimental pseudo-energy restraints were applied to the *in silico* pipeline. Transition path movies and *Barrier Tree* tracings were manually visualized using VARNA and Adobe After Effects.

## Data Availability

All study data are included in the article.

## Supporting Information

This article contains supporting information.

## Author Contributions

H.V. Investigation, conceptualization, visualization, data analysis, writing original draft

A.N.J. Conceptualization, writing original draft, funding acquisition, resources, supervision

## Acknowledgements

The authors thank Dr. David Klingler for extensive insight during project conceptualization. Support was also provided by Dr. Lucy Fallon for additional support for data analysis and visualization. We would like to thank the Ding lab for initial assistance with the DaVinci program. We also extend thanks to Young-suk Lee from KAIST for insight with visualizing temperature-dependent probing trends. We would like to thank the members of the Jones Lab for additional discussion. A portion of the computational research was conducted on the Torch High Performance Computer at New York University (NYU), supported by the NYU High Performance Computing resources, services, and staff expertise. Neither artificial intelligence nor large language models were used for the writing of this manuscript, but the authors used Claude (Anthropic) solely to assist in drafting or troubleshooting Python scripts for data processing, clustering, and visualization. All generated code was thoroughly reviewed, tested against manual checks, and modified by the authors.

